# Single-molecule fluorescence assay of primary and secondary antibody kinetics

**DOI:** 10.64898/2026.12.09.772753

**Authors:** Katelyn Canedo, Abdullah Husain, Daniel Park, Jiah Kim, Kyu Young Han

## Abstract

Antibody-antibody interactions play a critical role in a wide range of immunoassays and fluorescence imaging techniques. However, kinetics governing primary and fluorophore-labeled secondary antibody interactions remain limitedly characterized. Here, we present a single-molecule fluorescence assay that directly quantifies the association, dissociation, and equilibrium dissociation constants of fluorescently labeled secondary antibodies with surface-immobilized primary antibodies. We confirm the robustness of our assay as demonstrated by effective surface passivation, minimal photobleaching, uniform illumination, and efficient regeneration over repeated cycles. We measure the binding kinetics of various secondary antibody formats, including whole IgG, F(*ab’*)_2_, F(*ab’*), Fc-specific F(*ab’*), and nanobodies. Our method can reliably measure the kinetics of smaller antibodies that are often challenging to measure with traditional techniques. Additionally, we demonstrate that dissociation kinetics can be tuned by varying buffer conditions. Overall, this work establishes our single-molecule fluorescence assay as a useful tool complementary to conventional approaches for quantitatively characterizing antibody-antibody interactions.

## Introduction

Antibody-antibody interactions are foundational to numerous applications in chemistry and biology, including western blotting, enzyme-linked immunosorbent assay (ELISA), flow cytometry and immunofluorescence^1-4^. In these methods, primary antibodies that specifically recognize target antigens are noncovalently labeled with secondary antibodies conjugated to fluorophores or other tags. This indirect detection strategy amplifies signals, offers versatile labeling options, and reduces cost by eliminating the need to directly label primary antibodies^1^.

Diverse antibody formats have been used as secondary antibodies. Whole immunoglobulin G (IgG) is the most widely used^5^, in which two heavy and two light chains arranged in a flexible Y-shaped configuration and the two F(*ab’*) arms recognize antigen, while the Fc region mediates effector functions and determines subclass-specific behavior^6^. Antibody fragments such as F(*ab’*)_2_ and F(*ab’*) are often used due to their smaller size and reduced Fc-mediated background^7-12^. Even smaller antibodies like nanobodies have become popular for diagnosis or therapeutic approaches^13^, multiplexed labeling^14, 15^ and super-resolution imaging^16, 17^. Despite these structural distinctions, quantitative comparisons of how antibody formats affect primary-secondary binding kinetics remain limited, especially when secondary antibodies are labeled with fluorophores^18, 19^.

Traditionally, surface plasmon resonance (SPR) has been used to quantitatively measure the kinetics and affinity of biomolecules including antibody-antibody interactions^20, 21^. It detects binding events in real-time by monitoring refractive index changes near a thin gold film or gold nanoparticles^22^. However, SPR experiments occasionally suffer from mass transport limitations^23^ and severe nonspecific binding^24^, particularly when small proteins or fluorescently labeled proteins are used^19, 25, 26^. This may lead to underestimation of the association rate constant and unreliable kinetic measurements.

Single-molecule (SM) fluorescence methods offer an alternative approach that circumvents these limitations^27-29^. These techniques directly count binding events and monitor association and dissociation of individual fluorescently labeled molecules on a surface where their interaction partners are immobilized. Especially, the robust surface passivation strategies used in SM assays substantially reduce nonspecific binding of proteins^30-34^. In addition, imaging buffers that consist of an oxygen scavenger system and reducing/oxidizing chemicals can significantly extend the observation time of single-molecule fluorescence^35, 36^.

Here, we present a SM fluorescence kinetic assay that quantifies the association rate constant (*k*_*on*_), dissociation rate constant (*k*_*off*_), and equilibrium dissociation constant (*K*_*D*_) for the binding of fluorophore-labeled secondary antibodies to primary antibodies. We obtained these kinetic parameters by counting SMs over time. Our approach enabled direct comparison of commonly used antibody formats, including whole IgG, F(*ab’*)_2_, F(*ab’*) and nanobodies, for which accurate kinetic measurements by traditional methods are often challenging. When necessary, individual binding behavior was further analyzed using single-molecule time traces and super-resolved localization images. These results provide valuable insights into the selection, optimization and application of secondary antibodies for quantitative biosensing and immunofluorescence imaging.

## Results and Discussion

To measure the binding (association) and unbinding (dissociation) rates of fluorophore-labeled secondary antibodies against primary antibodies, we devised a SM assay based on our previous work^37^. We aimed to measure several secondary antibodies including whole IgG, F(*ab’*)_2_, F(*ab’*) and nanobodies interacting with primary antibodies. For fluorescent labeling, AZDye 647 (AZ647), an analog of Alexa Fluor 647 (AF647), was used. A flow chamber coated with polyethylene glycol (PEG) and a trace of biotin-PEG was incubated with neutravidin and subsequently biotinylated primary antibodies (Figure 1A, See Experimental Section)^37, 38^. While time-lapse single-molecule images were acquired using a total internal reflection fluorescence (TIRF) microscope^39^ at 3-second intervals, a secondary antibody solution (e.g., F(*ab’*)-AZ647 at 2 nM in an imaging buffer) was injected into the flow chamber. The number of SM spots, corresponding to secondary antibody binding events, gradually increased over time (Figures 1B-C, Supplementary Movie 1). After 10-20 minutes, when a sufficient number of molecules (≥1,000) bound to surface, the imaging buffer was added to wash out any unbound secondary antibodies, which allowed us to observe dissociation events. As a result, real-time binding and unbinding events were recorded, analogous to SPR sensorgrams (Figure 1B).

**Figure 1.**
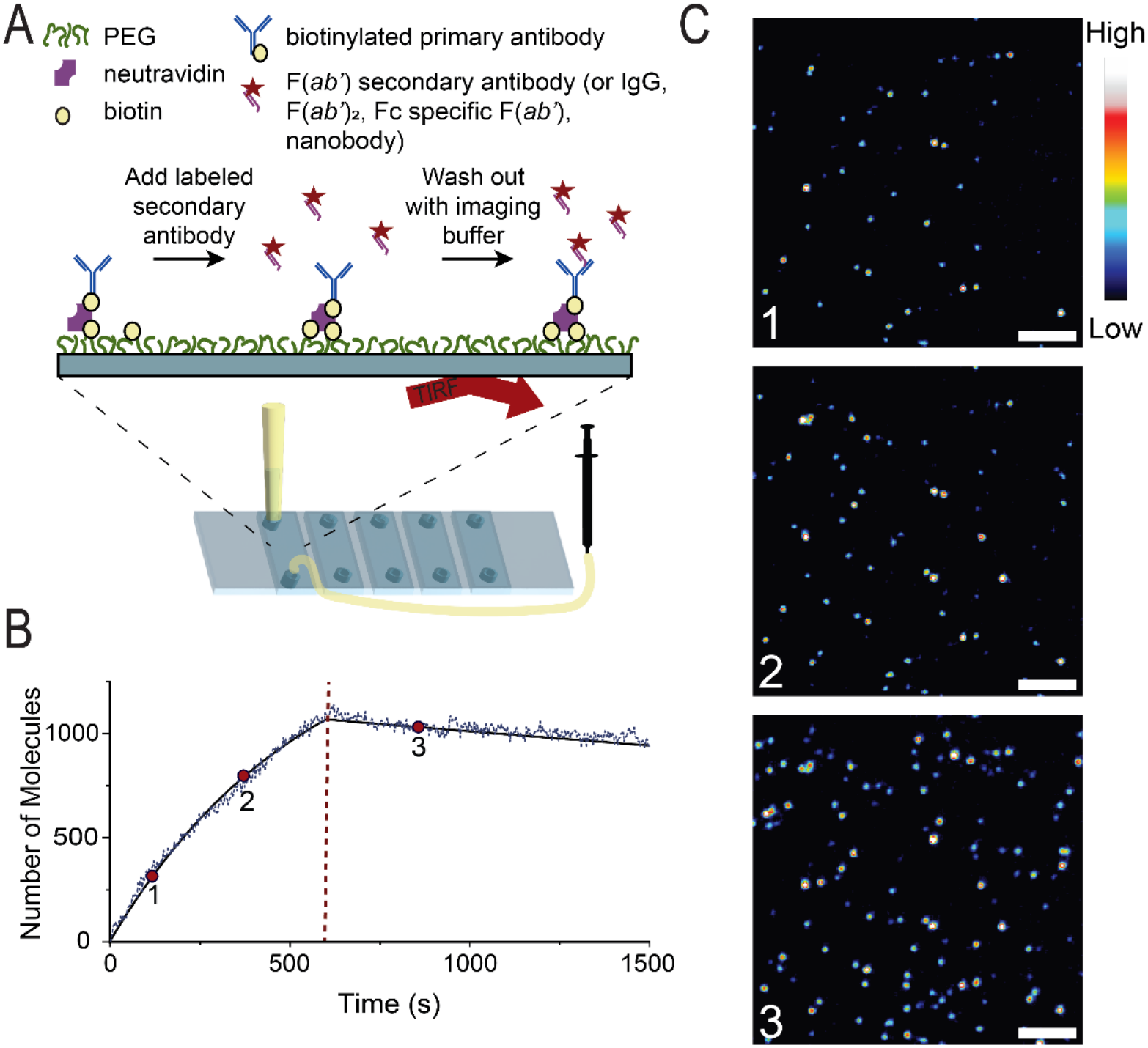
Single molecule (SM) assay for measuring the binding and unbinding rates of fluorophore-labeled secondary antibodies to primary antibody. (A) Schematic diagram of SM assay experiments. (B) SM curve results of F(*ab’*) AZ647 with a curve fit (black solid line). (C) Representative single-molecule images and corresponding histograms of bound secondary antibodies at the time points indicated in (B). Dotted red line indicates washout and start of dissociation observation. Scale bar, 5 µm.

To assess the robustness of our SM assay, we first analyzed the quality of surface passivation by incubating 5 nM F(*ab’*)-AZ647 for 5 minutes in the absence of primary antibodies and capturing several regions of interest (ROIs) (Figure 2A). Nonspecific binding of secondary antibodies was negligible, given less than 25 molecules were present in each ROI. This corresponds to <0.0025 molecules per μm^2^ and accounts for <3% of binding events.

**Figure 2.**
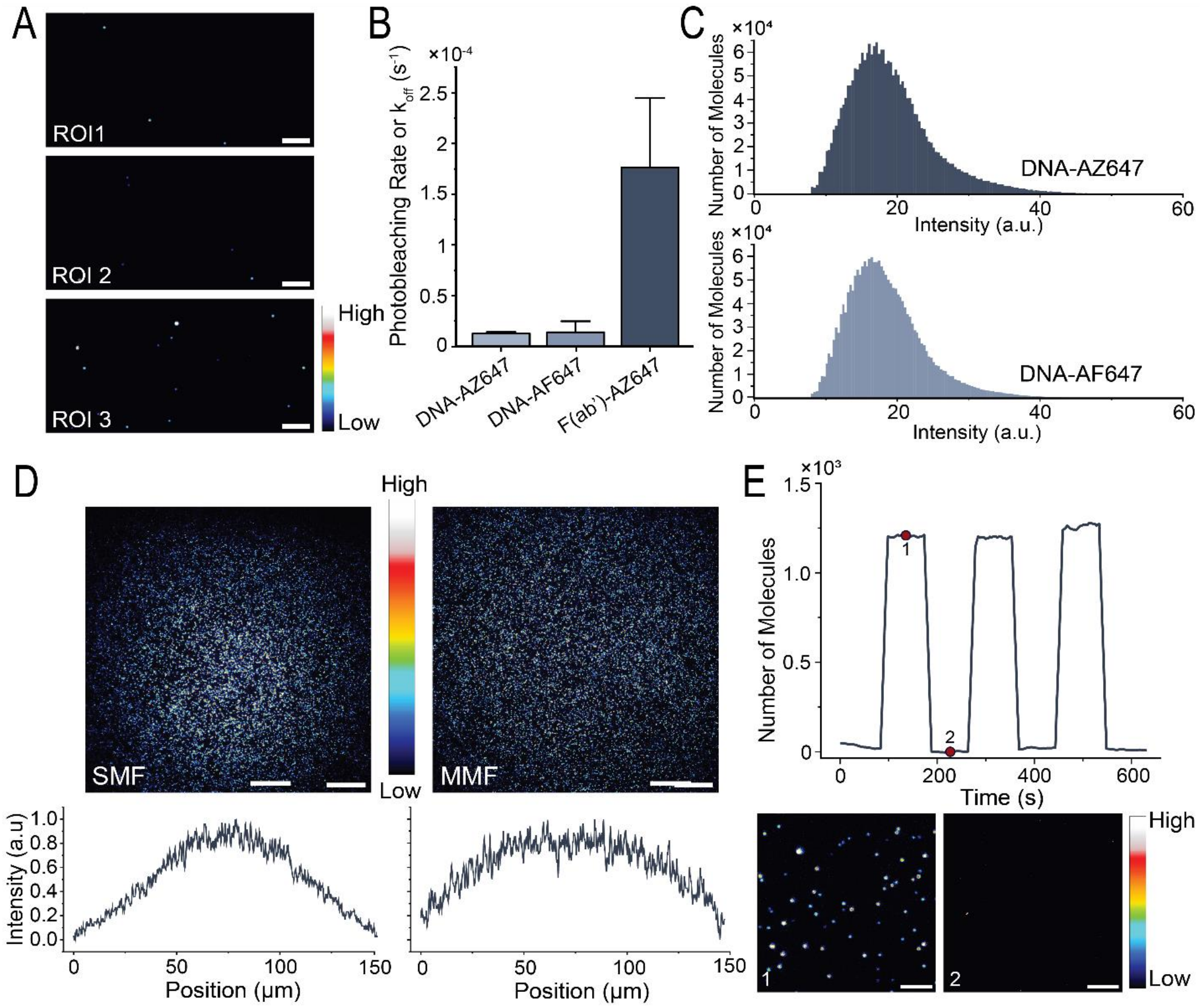
Robustness of single-molecule assay. (A) Randomly selected regions from imaging field of view showing negligible nonspecific binding within flow chambers. Photobleaching (B) and histogram (C) comparison between ssDNA-AZ647 and ssDNA-AF647. (D) FOV images with single mode fiber (SMF) or fiber optic despeckler with multimode fiber equivalent (MMF) excitation and corresponding line profiles. (E) Surface regeneration using Gly-HCl buffer at pH 2.0. Top: Time trace showing reproducible binding (1) and unbinding (2) after washing with regeneration buffer. Note that there is a 10-minute incubation period of the antibody not shown here. Bottom: Numbers in the top plot correspond to the respective time-frame images. Scale bars, 5 µm (A, E) and 20 µm (D).

We evaluated the extent to which photobleaching affects the measured dissociation rates. As a reference, biotinylated single-stranded DNA labeled with AZ647 was used to monitor fluorescence intensity loss under the same illumination conditions as the SM assay (Figures 2B and S1). The photobleaching rate of the reference sample was 1.3 × 10^-5^ s^-1^, which is ∼10 times slower than the dissociation rate of secondary antibodies, ensuring that photobleaching is minimal in our SM assay. To ensure ssDNA is a valid reference for photobleaching, it was compared to biotinylated anti-rabbit IgG labeled with AZ647 to measure photobleaching differences between DNA and protein. Their photobleaching rates were very similar (Figure S1B). We also confirmed that the fluorescence intensities and photobleaching rates of AZ647 were nearly identical to those of AF647 (Figures 2B-C).

For analysis in immobilized SM experiments, it is common to require more than 1,000 molecules to perform statistical analysis and accurately represent heterogeneity^40^. We used flat-field illumination that provides uniform excitation over a large field of view (FOV) (∼140 μm × 140 μm) and prevents higher photobleaching at the center (Figure 2D), ensuring the imaging density of 0.05-0.2 molecules/μm^2^ for unbiased single-molecule analysis^41^.

We investigated whether flow chambers can be reused similar to SPR^42^ or other SM measurements^43^. We tested 10 mM glycine-HCl buffer at different pH values (1.5, 2.0, and 2.5) to demonstrate suitable surface regeneration. After incubating secondary antibodies in the flow chamber for 10 minutes, the total number of molecules was counted for 30 frames, and the chamber was regenerated using glycine buffer for 5 minutes. Following washout with phosphate buffered saline (PBS), the residual number of molecules was counted again for 30 frames. Over three regeneration cycles, we observed minimal loss in the total number of molecules. We opted to use regeneration buffer at pH 2.0 as it performed the best compared to the other two (Figures 2E and S3). When glycine buffer alone was not sufficient to regenerate, a 405 nm laser (<2 W/cm^2^) was additionally used to photobleach any remaining bound secondary antibodies.

Next, we examined whether our assay follows pseudo first-order binding kinetics. In all experiments, the secondary antibody concentration was in excess compared to the immobilized primary antibodies to minimize depletion of secondary antibodies. Using IgG-AZ647 as an example, we confirmed that the observed binding rate (*k*_*obs*_) varied linearly with the concentration of secondary antibodies i.e., *k*_*obs*_ = *k*_*on*_ × [A] + *k*_*off*_, where *k*_*on*_ is the association rate constant, *k*_*off*_ is the dissociation rate constant, and [A] is secondary antibody concentration (Figure 3A). Linear curve fitting yielded a slope and y-intercept corresponding to *k*_*on*_ and *k*_*off*_, respectively. Notably, these kinetic rates agree well with the measured SM association and dissociation rates at each concentration of secondary antibodies (Figure 3B), validating the method used to extract kinetic parameters. Further investigation into the observed kinetics was performed by an extended association or dissociation observation time (Figure S3). This guarantees that our imaging parameters are suitable, as there is strong agreement in kinetic constant values between standard experiments and extended observations, as well as agreement in residual plots of long association.

**Figure 3.**
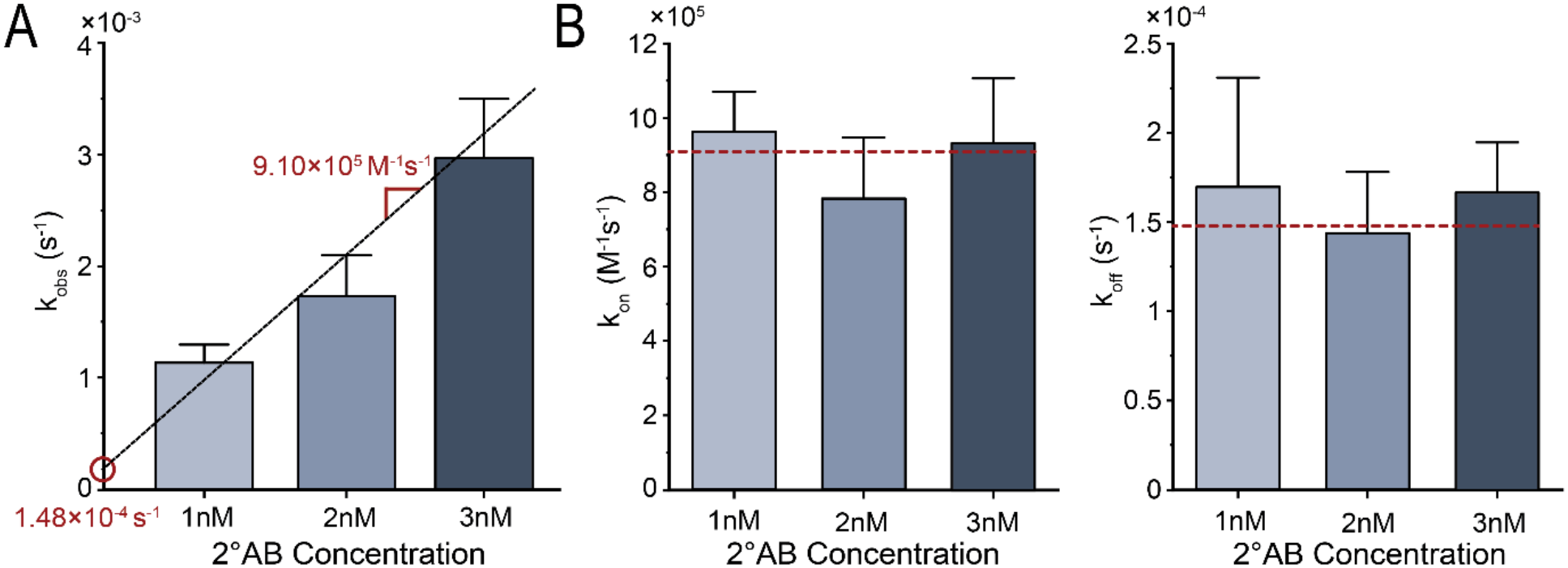
(A) Secondary antibody (IgG-AZ647) concentration dependency plot of apparent binding rates with fit values of k_on_ and k_off_. (B) Measured k_on_ and k_off_ values for varying concentrations (red dotted line: fit values from (A)).

We performed SM binding/unbinding assays for five distinct secondary antibody variants: polyclonal anti-rabbit whole IgG, F(*ab’*)_2_, F(*ab’*), Fc-specific F(ab’), and polyclonal anti-rabbit nanobodies. The association rate constants span 7.4 × 10^5^ to 1.0 × 10^6^ M^-1^s^-1^ (Figure 4A), and the dissociation rate constants range between 1.4 × 10^-4^ and 2.4 × 10^-4^ s^-1^ (Figure 4B). The latter indicates that approximately 50% of the bound secondary antibodies are dissociated from the primary antibodies within one hour. The equilibrium dissociation constants (*K*_*D*_) fall between 0.18 and 0.32 nM (Figure 4C). Overall, the kinetic parameters from SM experiments indicate small differences between antibody formats (Figures S4-5); however, their values remain largely comparable to previously reported works^21^. The coefficient variation in *K*_*D*_ for three repeated experiments across several antibody formats on average was ∼6% for our SM assay, highlighting its excellent reproducibility (Figure 4D).

**Figure 4.**
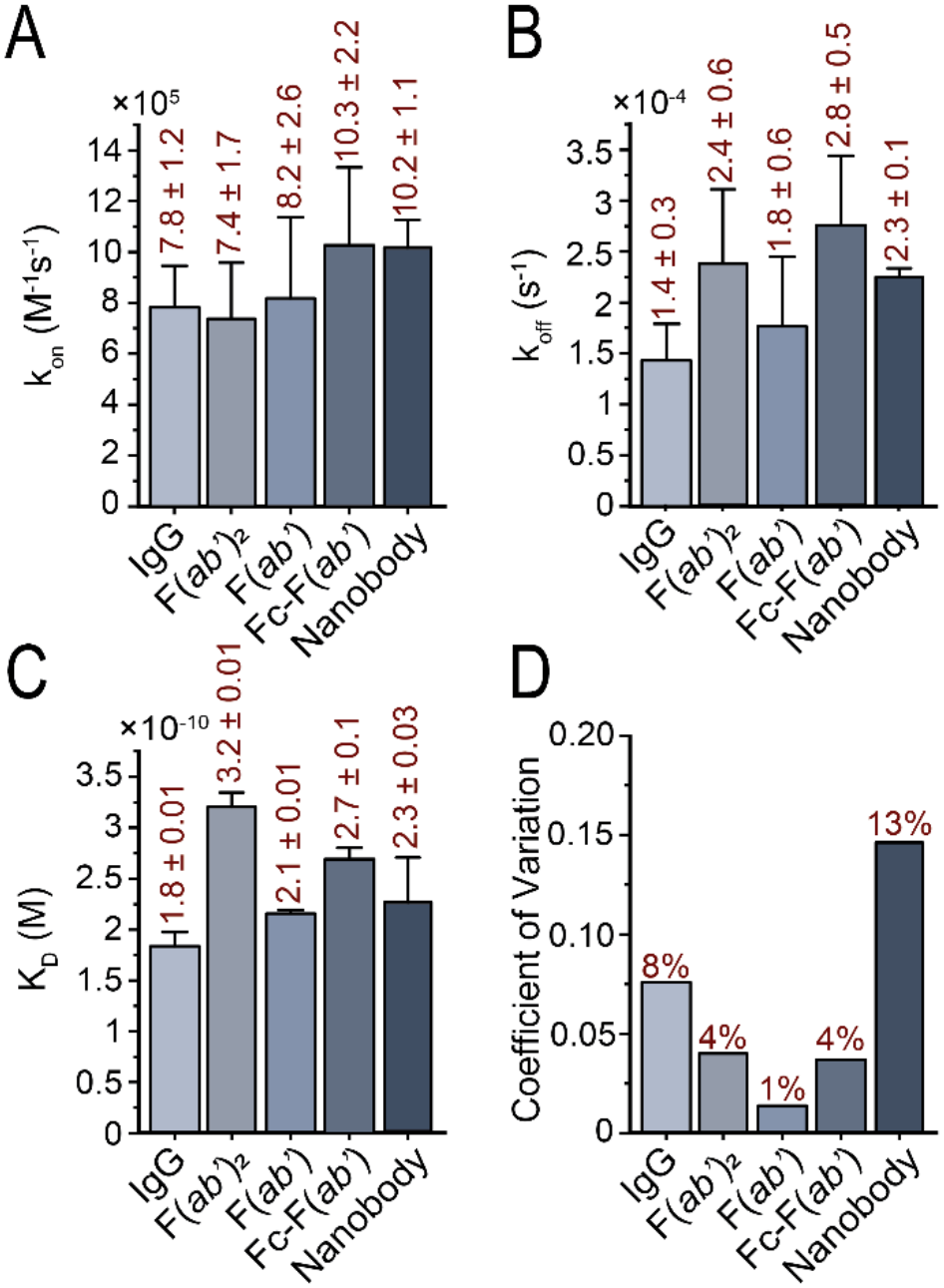
Bar plots of all antibody formats for (A) association rate constant, (B) dissociation rate constant, (C) equilibrium dissociation rate constant, and (D) coefficient of variation across three repeat experiments.

Lastly, we tested whether our method could detect changes in the kinetic parameters of primary and secondary antibody interactions. We investigated different pH values and compositions of imaging buffers to see how they influence the dissociation rate constants using IgG-AZ647. PBS imaging buffer at pH 7.0 was treated as the standard as it was used for quantifying all antibodies. PBS buffer supplemented with 500 mM NaCl (pH 6.0) increased the dissociation rate ∼1.5-fold, whereas glycine-NaOH buffer (pH 9.0) produced stable binding and decreased *k*_off_ by ∼20-fold (Figure 5). Glycine-NaOH buffer (pH 9.0) likely stabilizes the interaction between primary and secondary antibodies by promoting a favorable local electrostatic environment. Meanwhile, the elevated ionic strength of the NaCl buffer (pH 6.0) may slightly weaken these interactions. The photobleaching rates for the three imaging buffers showed similar values (Figures S6).

**Figure 5.**
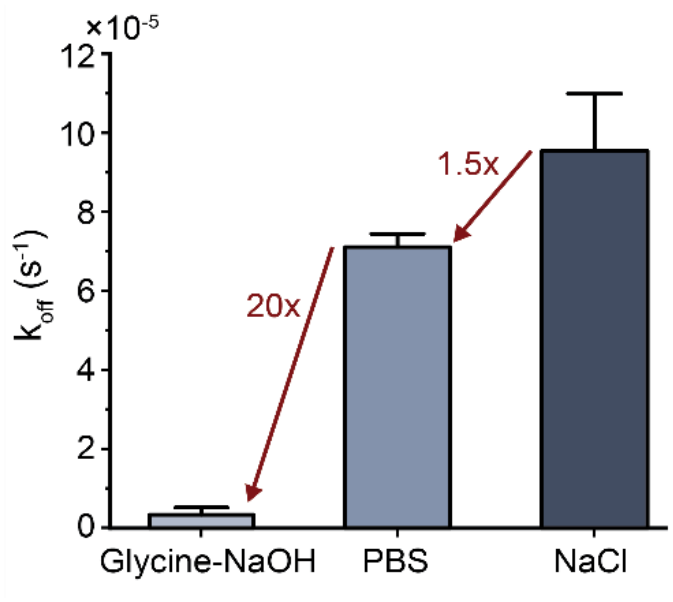
Single-molecule dissociation kinetics of IgG-AZ647 in different buffers.

To highlight the benefits of a single-molecule approach, we analyzed fluorescence time traces of IgG-AZ647 from standard and long association or dissociation observations (Figures S7). As expected, most molecules were bound during secondary antibody injection and either remained bound or underwent dissociation at later time points after washout. Step-wise photobleaching was occasionally observed (∼11%) during dissociation. Rarely, a step-wise increase in fluorescence intensity was observed. Single-molecule centroid localization analysis^44^ reveals that this is likely due to sequential binding of secondary antibodies to two primary antibodies located in a diffraction limited region. Because all the secondary antibodies are polyclonal, we initially expected to observe a mixture of populations in the binding affinity; however, only a single population was detected. This is likely attributed to the use of affinity-purified secondary antibodies, which select antibodies within a narrow binding affinity range.

Previous studies have reported that fluorophore labeling, particularly the degree of labeling (DOL), can impact antibody performance^45, 46^ and often reduce its binding affinity^25^. Our results show that the kinetic parameters of fluorophore-labeled secondary antibodies are comparable to those reported for unlabeled antibodies in the literature^21^, confirming that a moderate DOL (2–4 fluorophores per antibody) generally has negligible effects on binding affinity and yields optimal fluorescence intensity^46^. However, during the SM measurements, we observed a pronounced decrease in fluorescence intensity of nanobodies as their DOL increased from ∼1 to ∼3 (Figure S8), likely due to fluorophore self-quenching. This reduction prevented the reliable detection and identification of bound molecules.

Note that SPR measurements for fluorophore-labeled F(*ab’*) fragments and nanobody did not yield reliable kinetic parameters while whole IgG and F(*ab’*)_2_ showed adequate response unit changes and reproducibility across repeat experiments (Figures S9). This likely stems from severe nonspecific bindings of these smaller labeled antibodies in the SPR channels and the limited response observed for F(*ab’*) and nanobodies. Interestingly, *k*_on_ values measured by SPR were lower than those obtained by SM experiments, while *k*_off_ remains comparable (Figure 4 and Supplementary Table 1). This discrepancy is not due to the fluorophore labeling of antibodies, as SPR results for unconjugated and conjugated whole IgG and F(*ab’*)_2_ are similar. Our SPR results appear to be affected by mass transport limitations, resulting in an underestimation of the true association rate^23, 47^. While increasing the flow rate partially mitigated this effect (Figure S10), fully overcoming mass transport limitations remained challenging due to the limited flow rate of our SPR system (≤ 60 µL/min) and the fast-binding kinetics of the antibodies (∼10^6^ M^-1^s^-1^). By contrast, our SM assay avoided these issues through substantially reduced nonspecific binding, fast flow rates (∼150-175 µL/min), and low surface ligand density.

## Conclusions

Fluorophore-labeled secondary antibodies are widely used in bioimaging, but their kinetic parameters are rarely reported. We have used a SM fluorescence assay for quantifying the binding and unbinding kinetics between primary antibodies and various secondary antibody formats labeled with fluorophores. Through close monitoring of binding and unbinding events under SM imaging conditions, we show that our approach is an effective alternative to circumvent the potential limitations of traditional bulk sensing methods. Most notably, our approach does not suffer from nonspecific binding due to thorough surface passivation. Our results are reproducible and consistent across all tested antibody formats, suggesting that our assay can serve as a valuable complement to SPR.

Our SM fluorescence assay reports high sensitivity and robustness, especially in quantifying antibodies that are difficult to measure with traditional methods such as Fc-specific F(ab’) and nanobody. Although our method requires fluorophore labeling unlike label-free techniques such as SPR, it is versatile and compatible with any pairing of biotinylated primary antibodies and fluorophore-labeled secondary antibodies. For instance, it will enable systematic study of lot-to-lot variability, host-species dependence, and the effects of conjugation chemistry. Currently, we examined only three different buffers and their effects on dissociation; however, more thorough analysis could reveal additional strategies for controlling association and dissociation rates. Our study provides not only valuable kinetic information but also strategies to optimize antibody reagent selection for biosensing, enhance reproducibility in immunofluorescence workflows, and guide engineering of secondary antibodies for multiplexed imaging^48, 49^.

## Experimental Section

### Materials

Secondary antibodies were polyclonal anti-rabbit IgG (whole IgG, F(*ab’*)_2_, F(*ab’*) and Fc-specific F(*ab’*)) and polyclonal anti-rabbit nanobodies, purchased from Jackson ImmunoResearch. Anti-rabbit IgG antibodies were conjugated via *N*-hydroxysuccinimide (NHS) ester reaction^50^ to label with AZ647, a dye structurally similar to AF647. Labeled antibodies were filtered twice with NAP-5 filters, then concentrated with Amicon filters. Absorbances measured at 280 nm and 650 nm by NanoDrop (ThermoFisher) were used for calculating degree of labeling (DOL). All antibodies were labeled to a DOL of ∼3, except for nanobodies which were labeled with AF647 by a vendor to a DOL of ∼1.2. A degree of labeling for secondary antibodies (except nanobodies) was chosen as ∼3 because random fluorophore conjugation ensures ∼80% of the antibodies labeled are with more than two fluorophores, which could extend the observation time. For photobleaching experiments, anti-rabbit IgG was biotinylated via sulfosuccinimidyl-6-[biotin-amido]hexanoate (Sulfo-NHS-LC-Biotin) to a DOL of 1-2. Biotinylated anti-rabbit antibodies were purified with NAP-5 filter then labeled with AZ647 as described earlier. Primary antibody was monoclonal rabbit biotin anti-alpha tubulin. Antibodies prepared for SPR experiments were stored in PBS to avoid bulk shift interference and those for SM experiments contained glycerol. Single-molecule imaging buffer was made of Trolox (2 mg/mL) and dextrose (0.8% w/v) with an oxygen scavenger system composed of glucose oxidase (1 mg/mL) and catalase (0.04 mg/mL) added immediately before use. All materials used are listed in Supplementary Table 2.

### Single-molecule binding/unbinding assay

A flow chamber was prepared as previously described^37^. Briefly, glass slides with two holes (∼0.85 mm diameter) and coverslips were passivated with PEG and biotin-PEG. A flow chamber was constructed by sandwiching them using a double-sided tape. A pipette tip and tubing were secured into place with epoxy and allowed to dry at least 15 minutes prior to experiments. We incubated neutravidin (0.85 μM) for 2 minutes, followed by 250 µL of biotinylated primary antibody (250 pM) for 5 minutes with thorough PBS washes between steps. Secondary antibody solution at 2 nM was prepared in SM imaging buffer immediately before use. With 1 mL syringe and 27-gauge needle attached, antibody solution was injected into the pipette tip then pulled through using the tubing and additional syringe. Single-molecule images were acquired every 3 seconds for 5-20 minutes before additional imaging buffer was injected to wash out any unbound secondary antibodies. Dissociation was observed for 15-40 minutes before the surface was regenerated for the next experiment. Each antibody type was measured in different chambers. All experiments were repeated at least 3 times with fresh buffers and chambers.

Individual fluorescent molecules were detected throughout time-lapse images to generate time-resolved binding/unbinding curves using our custom MATLAB script^37, 41^. Images underwent thresholding specific to each image and molecules were counted if they exhibited a local maximum above the threshold and surrounding pixels were a fraction of the maximum. Dissociation rates (*k*_*off*_) were determined by fitting a mono-exponential decay function. Observed binding rates (*k*_*obs*_) were obtained using a pseudo first-order kinetic model, assuming a 1:1 Langmuir binding interaction between primary and secondary antibodies. Using the secondary antibody concentration and the measured *k*_*off*_, the association rate (*k*_*on*_), and equilibrium dissociation constant (*K*_*D*_) were calculated. Alternatively, *k*_*on*_ and *k*_*off*_ were independently derived by plotting *k*_*obs*_ as a function of secondary antibody concentration, yielding comparable results. Additionally, time traces of each single-molecule were examined using another custom script. This launches a user interface to view individual molecules and manually assign them binding or unbinding frames as well as view time traces for each (Figure S11A). Super-resolved localization images were acquired using SMAP software^51^.

For evaluating photobleaching effects, we injected flow chambers with neutravidin followed by biotinylated 18-nt single-stranded DNA (IDT) labeled with AZ647 (ssDNA-AZ647) or AF647. Samples were imaged for 15 minutes under the same imaging conditions used for antibody measurements. We assume the biotinylated DNA is bound strongly to neutravidin and any fluorescence loss over time is strictly due to photobleaching. Three excitation intensities measured at the back focal plane (10.5, 17.2, and 23 W/cm^2^) were each tested three times. Unless otherwise stated, an intensity of 10.5 W/cm^2^ was used for all experiments.

Three buffers (standard PBS at pH 7.0, 100 mM Glycine-NaOH at pH 9.0, and PBS with 500 mM NaCl at pH 6.0) were tested to observe if their compositions had any impact on the dissociation rates. Each buffer was mixed with SM imaging buffer prior to use. Photobleaching rates of biotinylated ssDNA-AZ647 were measured under each buffer condition and used to correct the dissociation rates of IgG-AZ647.

### Single-molecule imaging system

Our imaging system was constructed with an Olympus IX73 microscope with two decks similar to our previous work (Figure S11B)^52^. Excitation light from a 640 nm laser (Cobolt Bolero, Hübner Photonics) was passed through a fiber optic despeckler (F-DS-AFS105-FC/PC, Newport) to generate a uniform multimode fiber output. The despeckler was used to rapidly scramble speckle patterns generated by the multimode fiber from the single mode input^39^. For comparison, excitation light was also coupled with a single mode fiber (P5-630PM-FC-2, Thorlabs). The beam exiting the fiber was collimated and magnified 4× by a relay lens system. The beam was reflected by a multiband dichroic beamsplitter (Di03-R405/488/561/635, Semrock) and focused into a high numerical aperture (NA) objective lens (UPLXAPO60XO, NA 1.42, Olympus) to generate TIRF illumination. Fluorescence from the sample was collected with the same objective, relayed by a 1.67× magnification system and imaged by a scientific complementary metal-oxide semiconductor (sCMOS) camera (Sona11, Andor) whose effective pixel size is 110 nm. Illumination duration (100 ms) and interval (every 3-10 seconds) was controlled with a shutter system (SH05R and KSC101, Thorlabs) connected to an auxiliary output of the camera. All images were acquired by MicroManager^53^. To maintain z-position focus throughout long imaging sessions, a z-drift correction module was built^54^. A NIR beam (37-036, Edmund Optics) was sent to the sample, and its reflected beam was focused on a camera (DMK23U618, The Imaging Source). Using a custom MATLAB script, shifts in the reflected beam were assigned to displacement along the z-direction and corrected by moving a piezo z-stage (Z-insert-100, Piezoconcept).

### SPR measurements

Nicoya’s OpenSPR instrument was used to measure kinetics of interactions between primary antibodies and secondary antibodies (Figure S11C). Biotin sensor chips (SEN-AU-100-10-STRP-KIT, Nicoya) were loaded, and 10 mM HCl (pH 2-3) was injected at 150 µL/min to clean the chip surface. The flow rate was then adjusted to 20 µL/min, unless stated otherwise, and maintained for the remainder of experiments, and the chips were passivated with 0.5 µM streptavidin, then biotinylated primary antibodies were immobilized with high surface density (∼100 nM). Each secondary antibody format was measured at various concentrations (50, 100, 200, 400 nM) and regeneration buffer of glycine-HCl at pH 1.5 was used. All experiments were performed with PBS-Tween-20 as the running buffer, which was also used for all dilutions. A reference channel was used to correct the nonspecific binding. SPR results were evaluated using Nicoya’s TraceDrawer software to fit data with a 1:1 Langmuir curve. SPR experiments were carried out at least three times on different days and sensor chips. Unlabeled whole IgG was used to ensure reusability of chips used multiple days.

## Acknowledgments

We thank Kersten Schroeder and Nicole Verity for providing access and assistance to complete SPR experiments. This work was supported by NIH (R35GM138039 to K.Y.H.) and UCF Multidisciplinary Doctoral Fellowship (K.C.).

## Data availability

The Supplementary Information contains additional details on fluorophore photobleaching comparisons, long single-molecule time traces, regeneration tests, single-molecule intensity histograms, buffer-dependent fluorescence intensity, photobleaching and dissociation, DOL comparison of nanobody, SPR of unlabeled and labeled antibodies, and reagents.

