## Supplementary Information for "Single-molecule fluorescence assay of primary and secondary antibody kinetics"

### Characterization of primary and labeled secondary antibody interactions using single-molecule fluorescence imaging

*Correspondence should be addressed to J.K (jiahkim@illinois.edu) or K.Y.H. (kyhan@creol.ucf.edu).


#### Table of Contents


**S1:** Fluorophore photobleaching comparisons

**S2:** Long association and association

**S3:** Regeneration tests

**S4:** Single molecule curves and intensity histograms

**S5:** Single molecule curves of additional experiments

**S6:** Imaging buffer intensity, photobleaching, and dissociation

**S7:** DOL comparison of nanobody

**S8:** Time traces of single molecule experiments

**S9:** SPR of unlabeled and labeled antibodies

**T1:** SPR results for labeled and unlabeled antibodies

**S10:** SPR of labeled antibodies with adjusted flow rate

**S9 & ST2:** Materials and Methods

Supplementary Movie 1: Time lapse movie of IgG-AZ647 at 2 nM for association, washout, and dissociation periods.

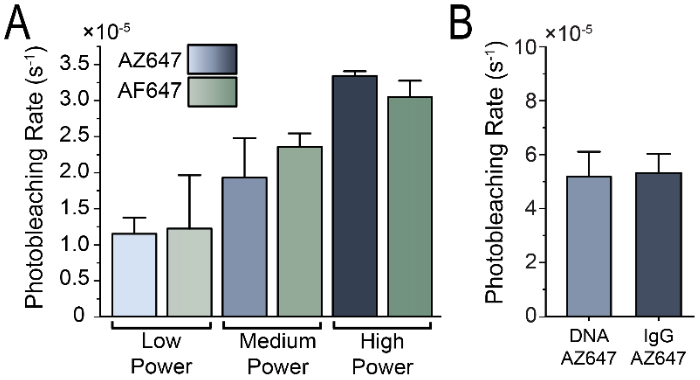


Figure S1. Photobleaching rate comparison for (A) ssDNA-AZ647 or AF647 for low, medium, and high excitation power (10.5, 17.2, and 23 $W/cm^2$) and (B) ssDNA-AZ647 and IgG-AZ647 at high excitation power (32 $W/cm^2$).

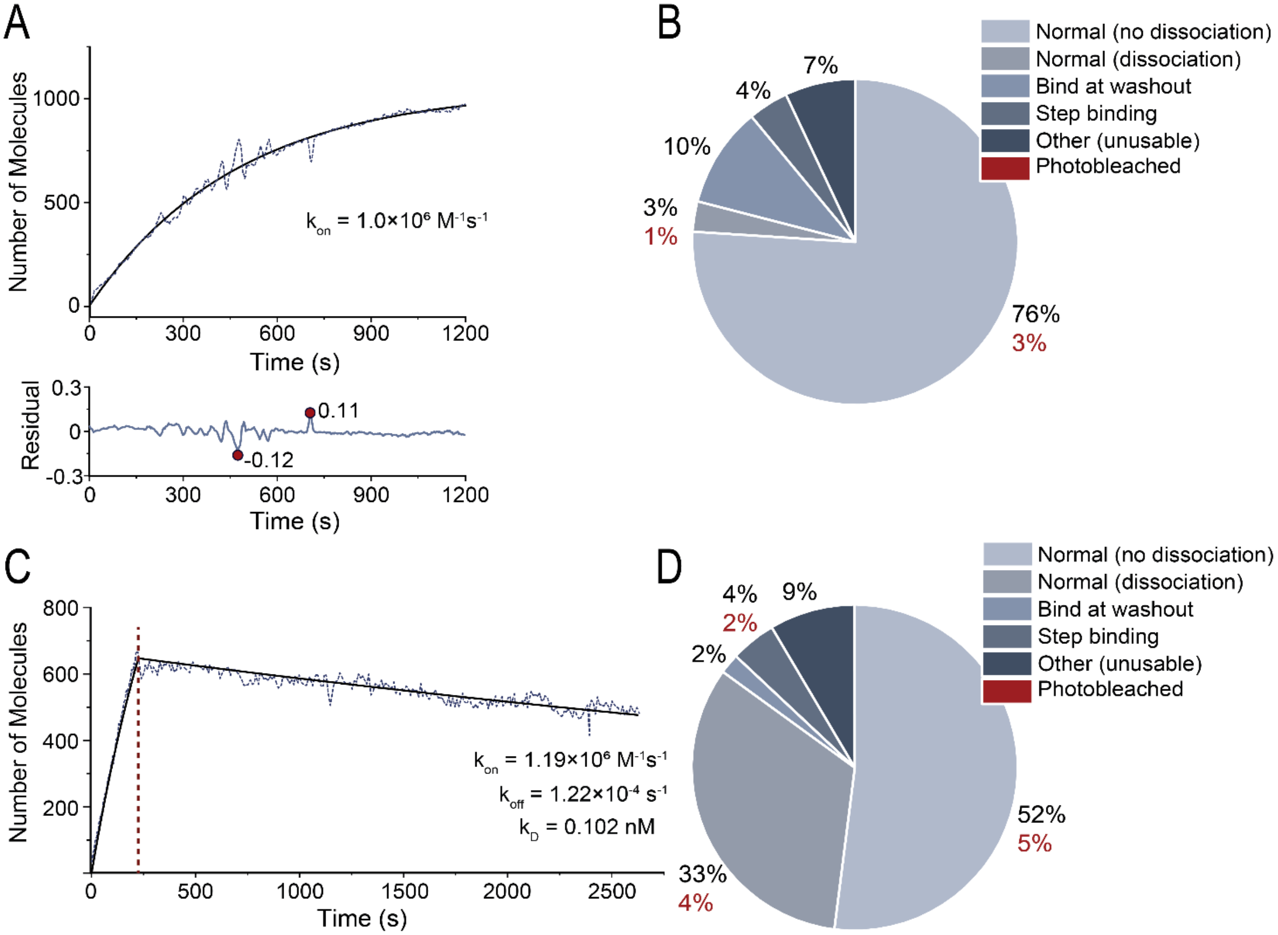


Figure S2. (A) Long association (20 minutes) for IgG-AZ647 with a residual plot below to highlight the goodness of fit. (B) Pie chart showing subpopulations found with (A) for ~200 single-molecule time traces. (C) Long dissociation (40 minutes) of IgG-AZ647. (D) Pie chart showing subpopulations found with (C) for ~200 single-molecule time traces. Dotted red line indicates washout and start of dissociation observation.

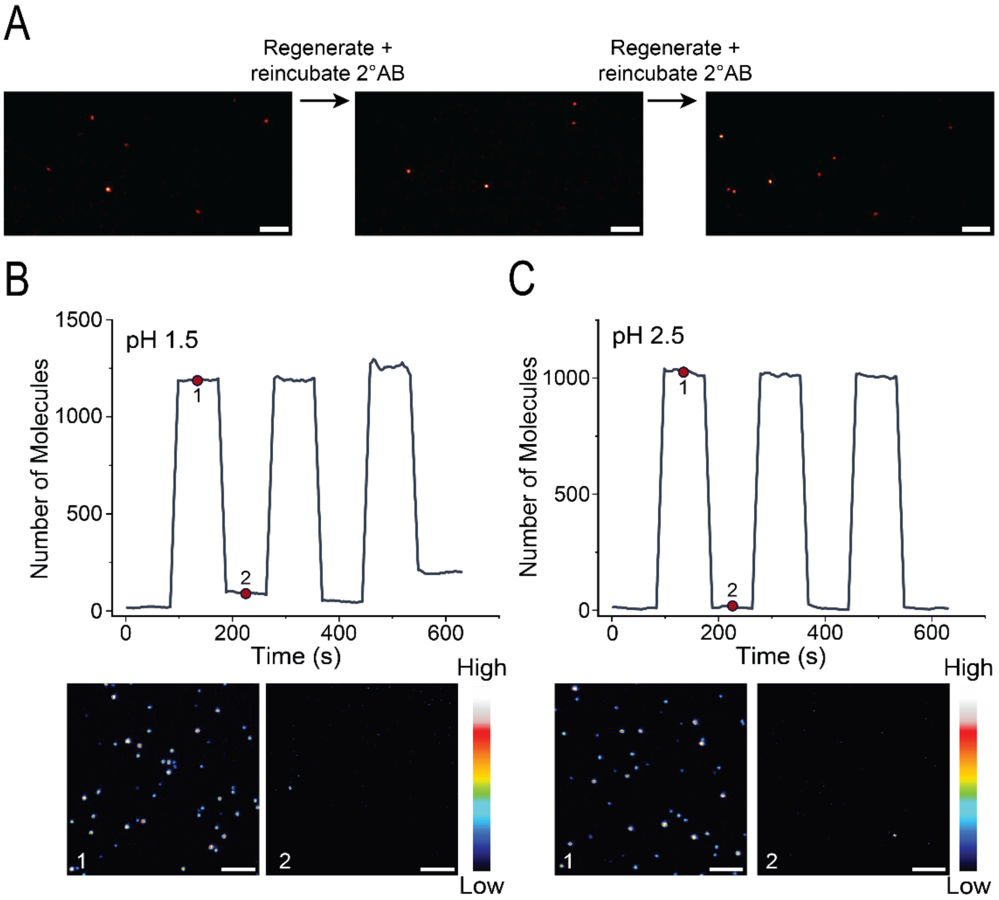


Figure S3. (A) Observed nonspecific binding of F(*ab’*)-AZ647 between surface regeneration treatments of glycine-HCl buffer at pH 2.0. Surface regeneration cycles showing reproducible binding and unbinding of molecules in glycine-HCl buffer at (B) pH 1.5 and (C) pH 2.5. Scale bar, 5 μm.

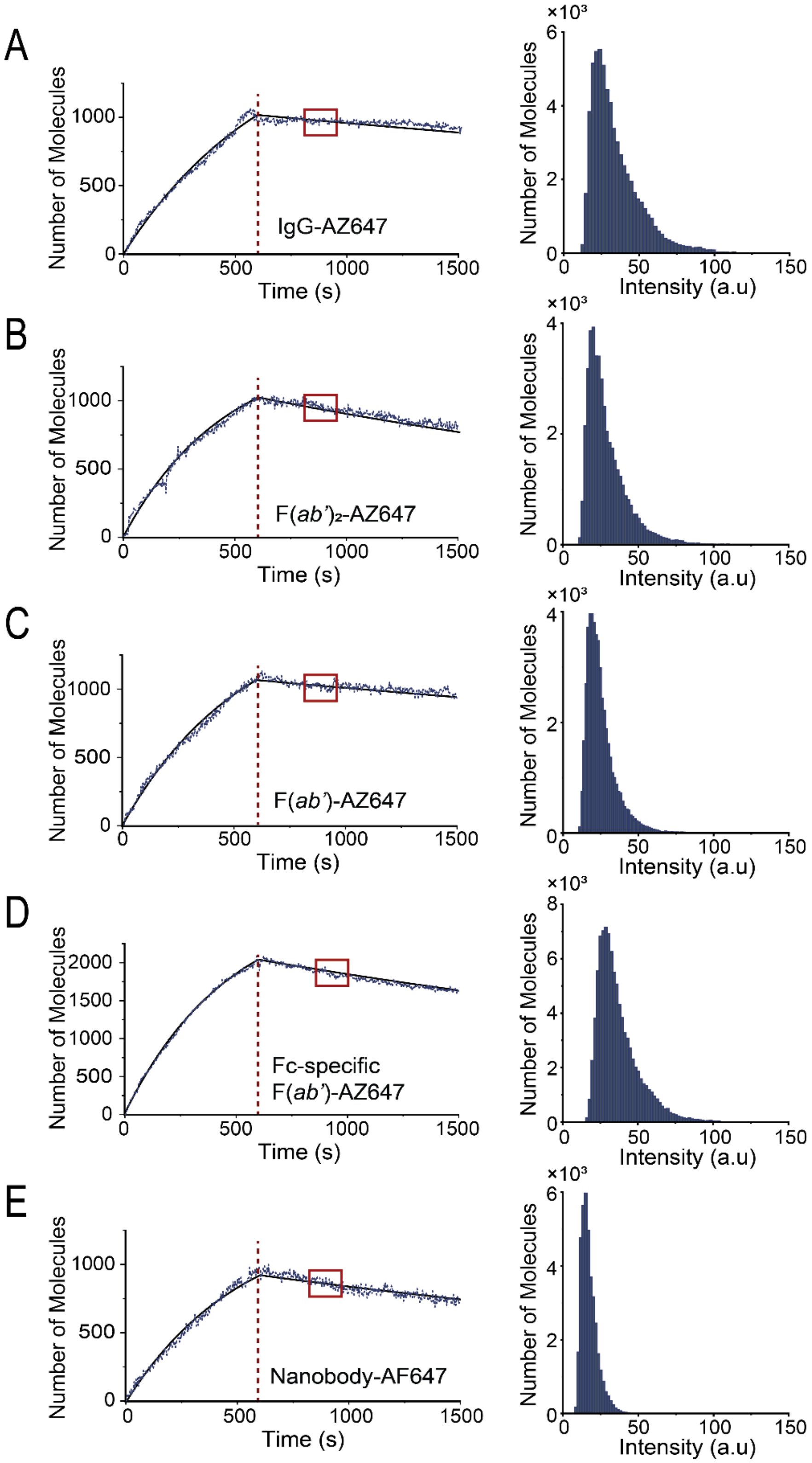


Figure S4. Single-molecule curves and their intensity histograms for 50 frames within the red box shown for (A) IgG-AZ647, (B) F(*ab’*)$_2$-AZ647, (C) F(*ab’*)-AZ647, (D) Fc-specific F(*ab’*)-AZ647, and (E) nanobody-AF647. Dotted red line indicates washout and start of dissociation observation. Variations in intensity histograms attributed to differences in thresholding for each antibody, slight day-to-day experimental changes, and the use of different flow chambers.

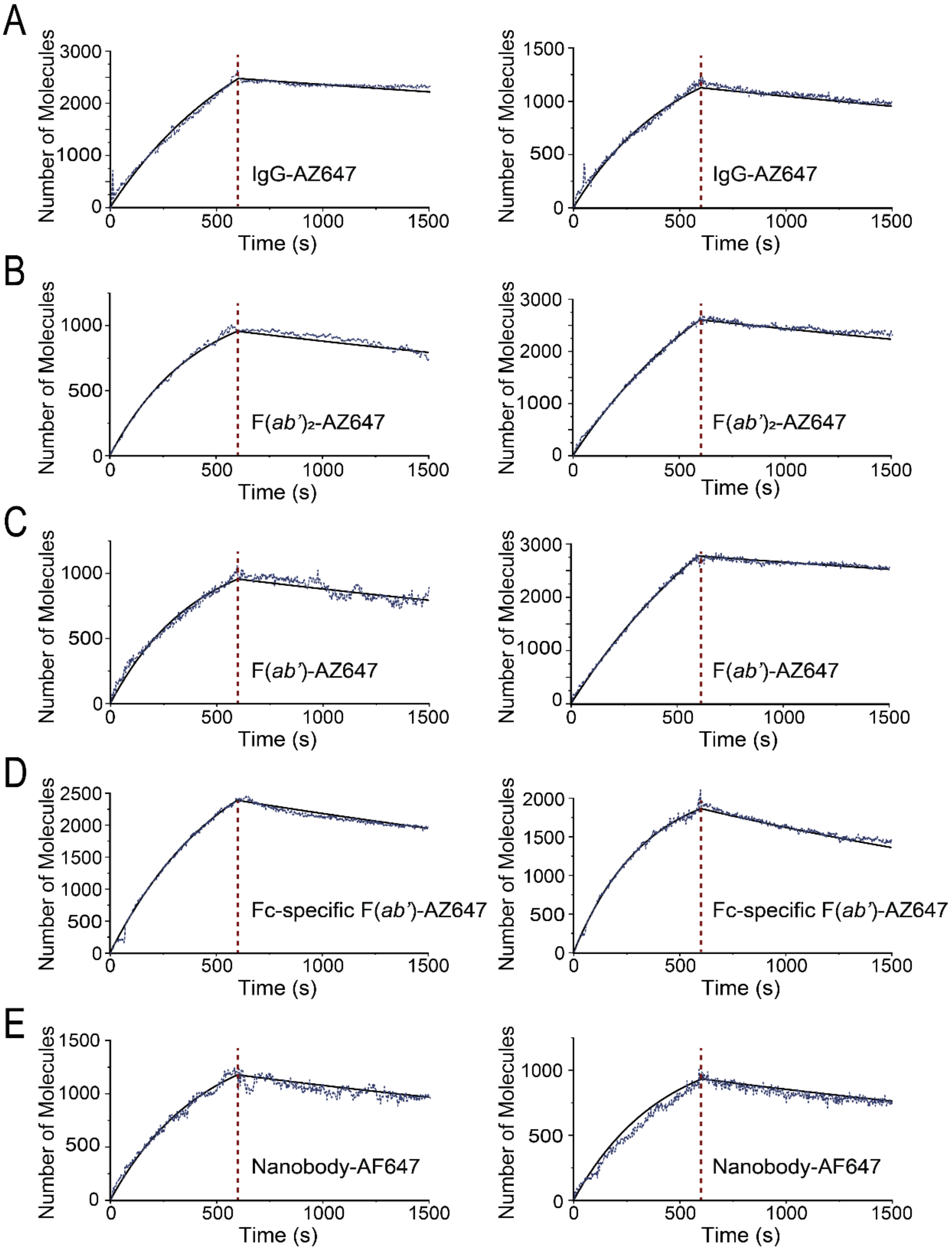



Figure S5. Two representative single-molecule curves for (A) IgG-AZ647, (B) F(*ab’*)$_2$-AZ647, (C) F(*ab’*)-AZ647, (D) Fc-specific F(*ab’*)-AZ647, and (E) nanobody-AF647. Dotted red line indicates washout and start of dissociation observation.

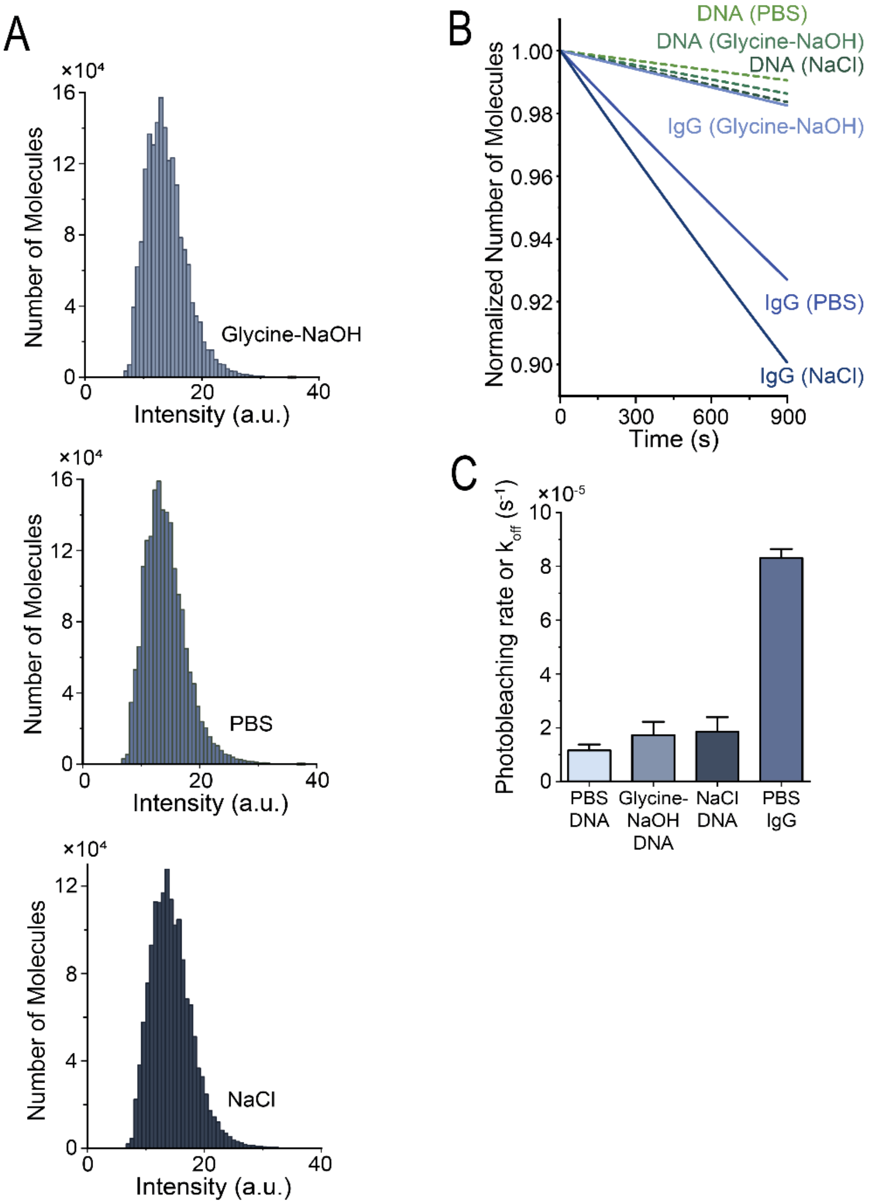


Figure S6. (A) Histograms comparing the intensity of ssDNA-AZ647 in different imaging buffers. (B) Dissociation and photobleaching of ssDNA-AZ647 and IgG-AZ647 in different imaging buffer compositions. (C) Photobleaching rate comparison for ssDNA-AZ647 in different imaging buffer compositions and dissociation rate of IgG-AZ647.

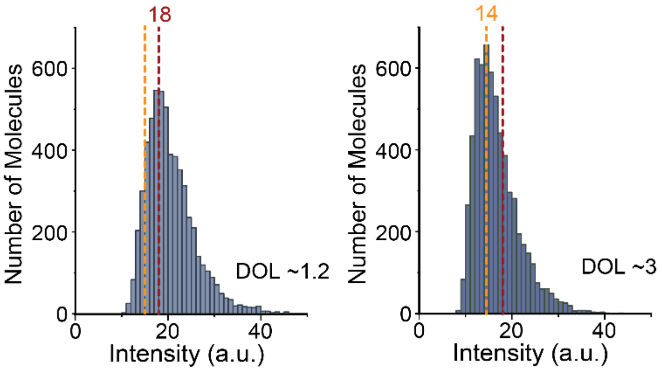


Figure S7. Histograms of nanobody-AF647 at DOL ~1.2 and nanobody-AZ647 at DOL ~3. Red dotted line represents mean intensity of DOL ~1.2 and yellow dotted line represents mean intensity of DOL ~3.

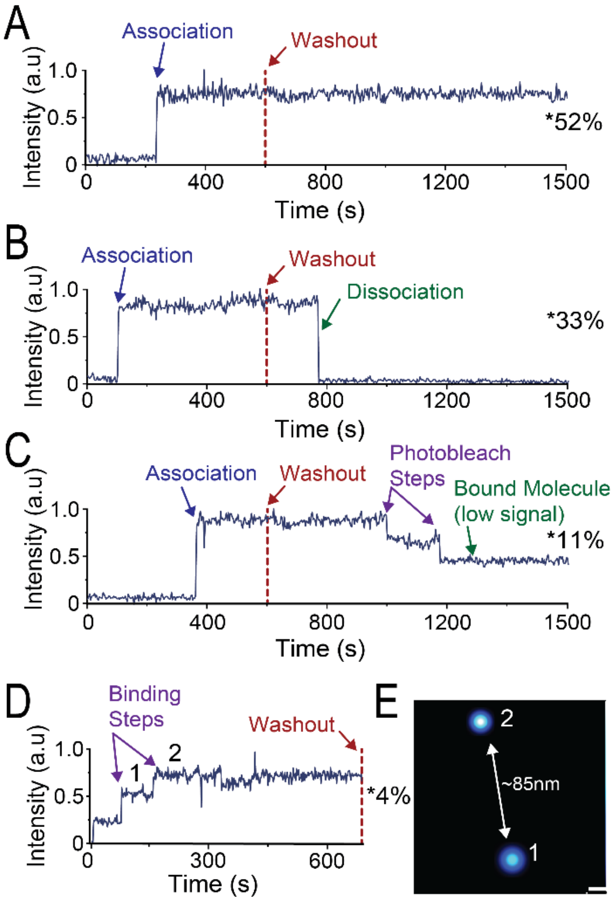


Figure S8. Single-molecule analysis of time traces. (A) Association followed by no dissociation, (B) Association followed by dissociation, (C) step-wise photobleaching followed by dissociation or photobleaching, and (D) step-wise binding during association with (E) inset showing localization of two distinct antibodies. Percentages in A-D are derived from ~200 molecules. Scale bar, 10 nm.

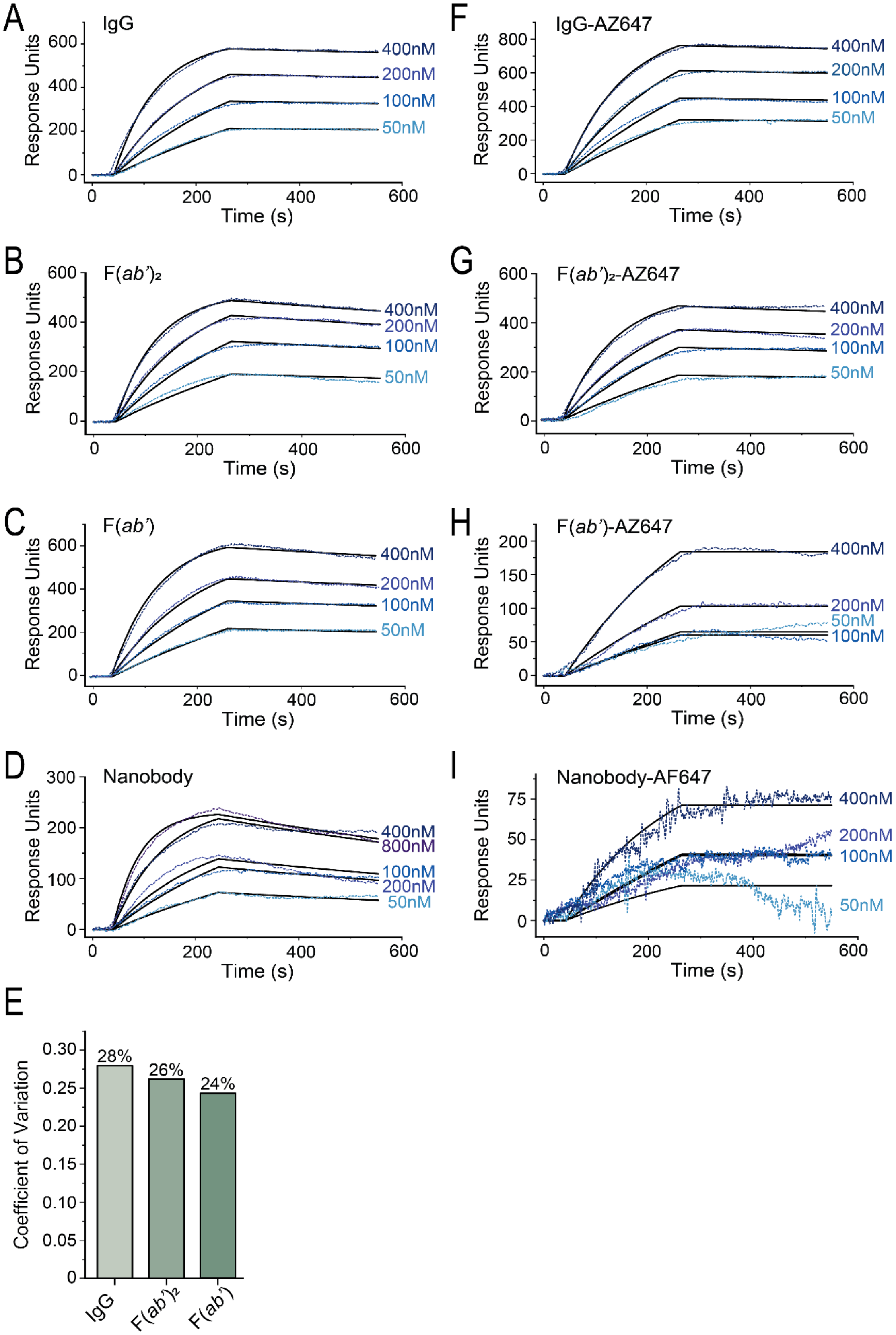


Figure S9. SPR experiments for unlabeled antibodies (A-D), coefficient variation for unlabeled antibodies (E) and fluorophore labeled antibodies (F-I). Unlabeled whole IgG, $F(ab')_2$, and F(ab’)

yielded reliable SPR curves with adequate response unit changes, whereas nanobodies showed poor response unit changes, with curves from different concentrations frequently overlapping. Fluorophore-labeled whole IgG and $F(ab')_2$ showed normal binding behavior but fluorophore-labeled F(ab’) fragments and nanobody failed to yield reliable kinetic characterization.

| *Antibody* | *Dye* | $k_{on}\ (M^{-1}s^{-1})$ | $k_{off}\ (s^{-1})$ | $K_D\ (nM)$ |
| --- | --- | --- | --- | --- |
| *IgG* | — | $3.22 \pm 0.25 \times 10^{4}$ | $1.77 \pm 0.50 \times 10^{-4}$ | 5.48 ± 1.53 |
| | AZ647 | $2.20 \times 10^{4}$ | $8.70 \times 10^{-5}$ | 4.00 |
| *F(ab')2* | — | $3.18 \pm 0.20 \times 10^{4}$ | $2.30 \pm 0.59 \times 10^{-4}$ | 7.27 ± 1.91 |
| | AZ647 | $2.50 \times 10^{4}$ | $1.60 \times 10^{-4}$ | 6.50 |
| *F(ab')* | — | $2.69 \pm 0.34 \times 10^{4}$ | $1.77 \pm 0.58 \times 10^{-4}$ | 6.40 ± 1.55 |
| | AZ647 | — | — | — |

* Fc-specific F(ab’) and nanobody were not reliably measured using SPR.

Table 1. Summary of kinetics of SPR experiments for labeled and unlabeled antibodies all performed at 20 μL/min flow rate.

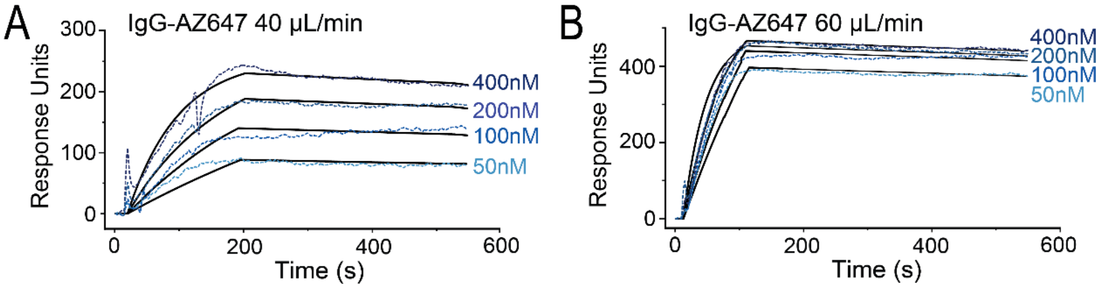


Figure S10. SPR experiments for optimization of flow rate with fluorophore labeled antibodies at (A) 40 μL/min and (B) 60 μL/min. Measured values of $k_{on}$, $k_{off}$, and $K_D$ were $3.07 \times 10^{4}\ M^{-1}s^{-1}$, $2.21 \times 10^{-4}\ s^{-1}$, and 7.19 nM for 40 μL/min and $7.03 \times 10^{4}\ M^{-1}s^{-1}$, $1.33 \times 10^{-4}\ s^{-1}$, and 1.89 nM for 60 μL/min.

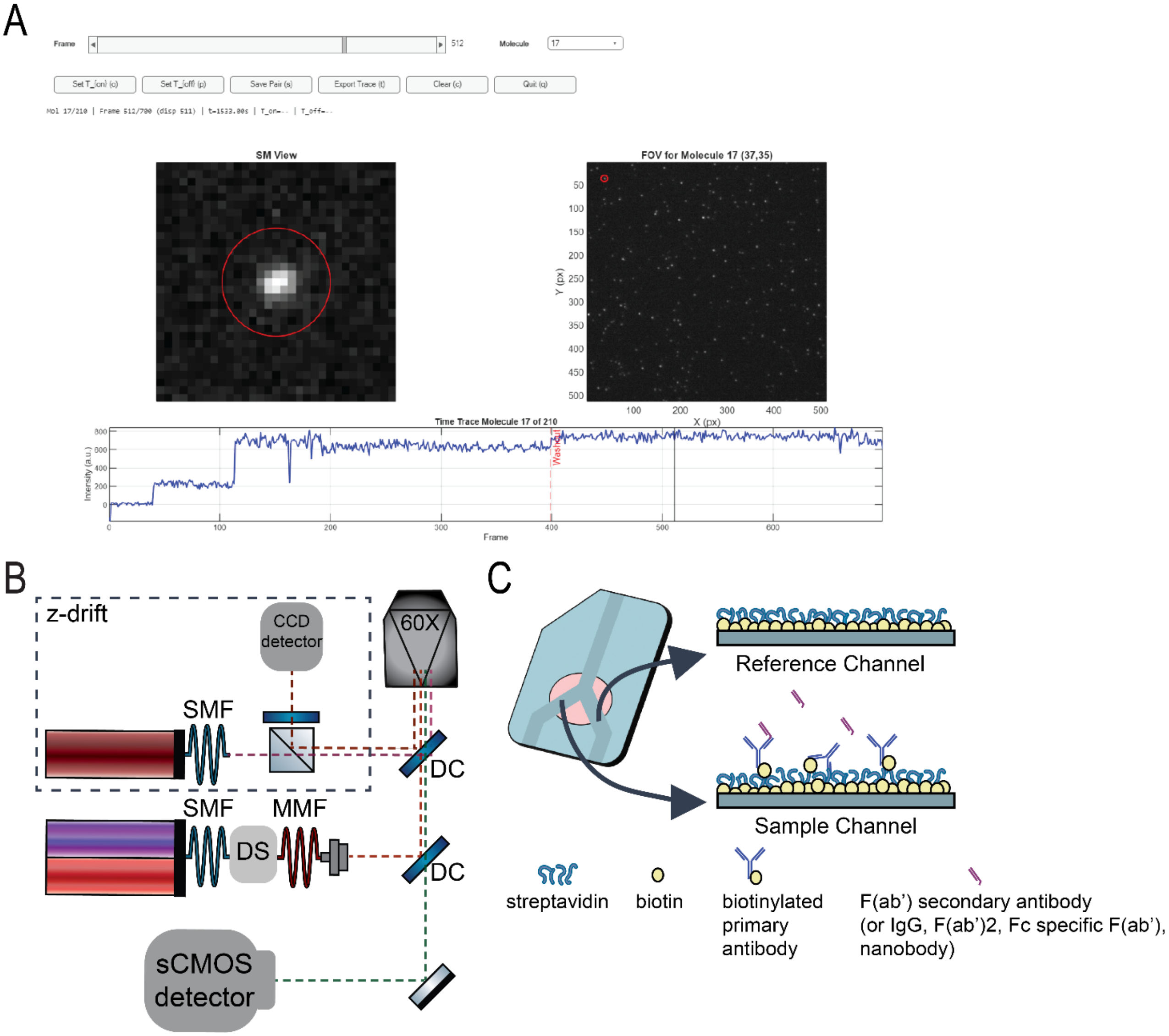


Figure S11. Experimental schemes. (A) MATLAB GUI for single-molecule time trace observation. (B) Simplified schematic of microscope. (C) Overview of SPR experiments.

Supporting Information

| | **Material** | **Company** | **Product #** | **Lot #** |
|---|---|---|---|---|
| Antibodies | AffiniPure F(ab')2 Fragment Goat Anti-Rabbit IgG (H+L) | Jackson Immuno | 111-006-144 | 162465 |
| | AffiniPure Fab Fragement Goat Anti-Rabbit IgG Fc Fragment Specific | Jackson Immuno | 111-007-008 | 156523 |
| | AffiniPure Fab Fragment Goat Anti-Rabbit IgG (H+L) | Jackson Immuno | 111-007-003 | 168044 |
| | AffiniPure Fab Fragment Goat Anti-Rabbit IgG (H+L) | Jackson Immuno | 111-007-004 | 170390 |
| | AffiniPure Goat Anti-Rabbit IgG (H+L) | Jackson Immuno | 111-005-144 | 170164 |
| | AffiniPure-VHH Fragment Alpaca Anti-Rabbit IgG (H+L) | Jackson Immuno | 611-004-215 | 174785 |
| | Alexa Fluor 647-conjugated AffiniPure-VHH Fragment Alpaca Anti-Rabbit IgG (H+L) | Jackson Immuno | 611-604-215 | 169433 |
| | Rb mAB alpha Tubulin [RM113] (biotin) | Abcam | AB222758 | 1070527-1 |
| Buffers and Reagents | Glycine | Sigma Aldrich | G7403-100G | SLCD7014 |
| | Hydrocholric acid solution (1.0N) | Sigma Aldrich | H9892-100mL | RNBJ3227 |
| | NeutrAvidin Biotin Binding | Thermo Scientific | 31000 | WI329783 |
| | Premixed PBS Buffer, 10x | Sigma Aldrich | 11666789001 | 54193000 |
| | Sodium bicarbonate | Sigma Aldrich | S6297 | SLBP5017V |
| | Sodium Chloride | Sigma Aldrich | 71376 | BCBQ6518V |
| | Sodium hydroxide | Sigma Aldrich | 71687 | BCBN7911V |
| | Tween-20 | Sigma Aldrich | P7949 | SLBM8978V |
| Antibody Labeling | Amicon Ultra 0.5 mL (10K) | Millipore | UFC501024 | 352499 |
| | Amicon Ultra 0.5 mL (30K) | Millipore | UFC503096 | R1MB66579 |
| | Amicon Ultra 0.5 mL (50K) | Millipore | UFC505096 | R7BA75172 |
| | AZDye 647 NHS Ester | Vector Laboratories | FP-1121-1 | 10540 |
| | Dimethyl sulfoxide | Sigma Aldrich | 276855 | SHBM3313 |
| | EZ-Link Sulfo-NHS-LC-Biotin | Thermo Fisher | A39257 | ZE389344 |
| | Glycerol | Millipore | 49767 | BCCG1229 |
| | Nap-5 Columns Sephadex | Cytiva | 17085301 | 18157934 |
| Imaging Buffer | Catalase from bovine liver | Sigma Aldrich | C1345-1G | SLCJ5891 |
| | Dextrose monohydrate | Sigma Aldrich | D9559-100G | SLBP8334V |
| | Glucose oxidase from aspergillus niger | Sigma Aldrich | G2133-50KU | BCCD5059 |
| | Trolox | Santa Cruz Biotechnology | sc-200810A | |
| PEG Passivation | Acetic acid, glacial | Fisher Scientific | A38S-500 | 241946 |
| | Acetone | Sigma Aldrich | 179124 | SHBM8636 |
| | Alconox Detergent | Research Products Int | 114010 | |
| | Biotin-PEG-SVA, MW 5,000 - 100mg | Laysan Bio | BIOTIN-PEG-SVA-5000-100MG | 176-45 |
| | Methanol | Fisher Scientific | A454-4 | 240562 |
| | MPEG-SVA-5000-1g | Laysan Bio | MPEG-SVA-5000-1GR | 176-94 |
| | N-(2-Aminoethyl)-3-aminopropyl-trimethoxysilane | Sigma Aldrich | 8191720100 | S8478372 |
| | Potassium hydroxide | Sigma Aldrich | 221473 | MKBX0565V |
| Single-Molecule | 0.75mm Wire Drill | Lasco Diamond Products | 1-0500-25 | |
| | 13mm Syringe Filter (0.22um) | Fisher Scientific | 09-720-3 | R1BB87010 |
| | 27GX1 1/4'” Disposable Hypodermic needle | Air-Tite Products | NEZ27114 | 241010 |

| | | | | |
|---|---|---|---|---|
| | Female Luer Lock PTFE Assembly, 28G, 1 Fitting(s) | Hamilton Company | 90628 | |
| | Protein LoBind Tube 0.5mL | Eppendorf | 22431064 | I187304Q |
| | Redi-Tip General Purpose Pipet Tips | Fisher Scientific | 02-707-500 | 24370233 |
| Microscope | 405 Blue Laser Diode Module | World Star Tech | TECBL-50GC-405-TTL | |
| | f=100 mm, Ø1" Achromatic Doublet, SM1-Threaded Mount, ARC: 400-700 nm | ThorLabs | AC254-100-A-ML | |
| | f=100 mm, Ø2" Achromatic Doublet, SM2-Threaded Mount, ARC: 400-700 nm | ThorLabs | AC508-150-A-ML | |
| | f=200 mm, Ø2" Achromatic Doublet, SM2-Threaded Mount, ARC: 400-700 nm | ThorLabs | AC508-200-A-ML | |
| | f=250 mm, Ø2" Achromatic Doublet, SM2-Threaded Mount, ARC: 400-700 nm | ThorLabs | ACT508-250-A-ML | |
| | f=400 mm, Ø2" Achromatic Doublet, SM2-Threaded Mount, ARC: 400-700 nm | ThorLabs | AC508-400-A-ML | |
| | f=400 mm, Ø2" Achromatic Doublet, SM2-Threaded Mount, ARC: 400-700 nm | ThorLabs | AC508-400-A-ML | |
| | f=50 mm, Ø1" Achromatic Doublet, SM1-Threaded Mount, ARC: 400-700 nm | ThorLabs | AC254-50-A-ML | |
| | f=60 mm, Ø1" Achromatic Doublet, SM1-Threaded Mount, ARC: 400-700 nm | ThorLabs | AC254-60-A-ML | |
| LSPR | Biotin-Streptavidin Sensor Kit | Nicoya | SEN-AU-100-10-STRP-KIT | |
| | Blunt-end injection tips | Nicoya | TIP-BLUNT-50 | |
| | SPR Education Kit | Nicoya | EK-PROA-IGG | |

Table S2. Materials for single-molecule assay and SPR experiments.
